# Positive selection and adaptive introgression at strongylocentrotid sea urchin gamete recognition proteins

**DOI:** 10.64898/2026.12.15.774387

**Authors:** Matthew R. Glasenapp, Grant H. Pogson

## Abstract

Broadcast-spawning marine invertebrates often exhibit species-selective fertilization mediated by gamete recognition proteins (GRPs) on sperm and egg surfaces. Although GRPs often evolve rapidly under positive selection and have been implicated in establishing reproductive isolation early in speciation, the selective pressures responsible for GRP divergence remain poorly understood. In sea urchins, selection at the sperm GRP bindin has been characterized across several genera, but previous studies lacked complete taxon sampling or full *bindin* sequences. Selection on the egg receptor EBR1 is largely unexplored because of its large size and variable structure. Here, we evaluated the molecular evolution of *bindin* and *EBR1* across all nine strongylocentrotid sea urchin species. Both genes showed strong pervasive and episodic selection, best interpreted under a model of sexual conflict. Among 102 additional reproductive genes, positive selection was enriched relative to the genomic background, driven mainly by egg genes. *Bindin* and *EBR1* also showed considerable gene tree discordance, and introgression between non-sister taxa was supported at both. At *EBR1*, exons 37–41 introgressed from *H. pulcherrimus* into *S. droebachiensis*, taxa that diverged 9.7–14.0 Mya. This region includes the core EBR repeats proposed to interact with bindin and contains 14 codons under pervasive or episodic positive selection, suggesting that the introgression was adaptive. At *bindin*, recent introgression between *S. droebachiensis* and *S. pallidus* was detected in exon 5, which contains a variable 7-amino-acid repeat. Although both genes showed rapid diversification, the observed introgression is inconsistent with either gene acting as a reproductive barrier locus during strongylocentrotid speciation.

## Introduction

Sea urchins have been central to our understanding of how reproductive barriers acting at fertilization contribute to reproductive isolation in broadcast-spawning marine invertebrates. Heterospecific crosses often show reduced fertilization success (Metz et al., 1994; Palumbi & Metz, 1991; Summers & Hylander, 1975), a selectivity that is mediated by the interaction between the sperm protein bindin (Glabe & Vacquier, 1977; Vacquier & Moy, 1977) and its egg receptor EBR1 (Kamei & Glabe, 2003). Gametic isolation has therefore been proposed as one of the first barriers to evolve during echinoid speciation, as many congeners appear to lack other barriers (Palumbi, 1992, 2009). Several lines of evidence support this hypothesis. First, *bindin* evolves rapidly under positive selection in several genera (Calderón et al., 2009; Geyer & Palumbi, 2003; McCartney & Lessios, 2004; Metz & Palumbi, 1996; Pujolar & Pogson, 2011), species pairs with more divergent *bindin* sequences show lower cross-fertilization success (Zigler et al., 2005), and *bindin* divergence accumulates faster in genera with sympatric species than in genera whose species are allopatric (Lessios & Zigler, 2012; Palumbi & Lessios, 2005). Second, theoretical models further suggest that speciation is a possible consequence of rapid *bindin* and *EBR1* coevolution (Gavrilets & Waxman, 2002; Van Doorn et al., 2001). *Bindin* has therefore been categorized as a speciation gene, implying a direct role in establishing reproductive isolation early in divergence (Blackman, 2016; Nei & Nozawa, 2011; Noor & Feder, 2006). However, the specific forms of selection driving *bindin* divergence remain poorly understood, and selection on *EBR1* is largely unexplored. Whether these genes restrict gene flow early in divergence, as expected of speciation genes, has also not been tested.

The major hypotheses for the rapid diversification of sea urchin gamete recognition proteins are sperm competition, sexual conflict, and reinforcement (Pujolar & Pogson, 2011; Swanson & Vacquier, 2002). Differentiating between these hypotheses is difficult because they are not mutually exclusive and make overlapping predictions about sequence divergence at both *bindin* and *EBR1* (Pujolar & Pogson, 2011). Studies characterizing the signals of selection at *bindin* across different genera suggest that reinforcement is possible (Geyer & Palumbi, 2003; Zigler et al., 2003) but not common (Geyer & Lessios, 2009; McCartney & Lessios, 2004; Pujolar & Pogson, 2011). The faster *bindin* divergence in genera with sympatric species is consistent with reinforcement (Lessios & Zigler, 2012), but it could also be explained without reinforcement if *bindin* divergence is required for species to coexist in sympatry without merging (Lessios, 2007). Furthermore, reinforcement cannot explain the repeated observations of selection not only between species but also between alleles within the same species (Levitan & Ferrell, 2006; Levitan & Stapper, 2010; Palumbi, 1999; Stapper et al., 2015). The leading hypothesis for the maintenance of within-species GRP polymorphism is sexual conflict mediated by polyspermy risk (Levitan & Stapper, 2010; Pujolar & Pogson, 2011). At high population densities, polyspermy risk favors egg protein alleles that reduce compatibility with common sperm genotypes, driving compensatory changes in sperm proteins (Levitan et al., 2019; Tomaiuolo & Levitan, 2010). Unlike sperm competition, sexual conflict therefore predicts selection on both *bindin* and *EBR1*. However, studies of the egg side have examined only short regions of *EBR1*, and no study has tested for selection across the full gene (Levitan et al., 2019; Levitan & Hao, 2025; Pujolar & Pogson, 2011; Stapper et al., 2015), leaving the relative roles of sexual conflict, sperm competition, and reinforcement unresolved.

Here, we characterized the molecular evolution of the complete *bindin* and *EBR1* genes across all nine species of the strongylocentrotid family. We tested both genes for positive selection to compare the selective pressures acting on sperm and egg proteins. After observing considerable gene tree discordance, we also tested for introgression. Finally, we screened an additional 102 reproductive genes for selection and introgression to place our findings in a broader genomic context. Our results reveal that *bindin* and *EBR1* have both evolved rapidly under positive selection but also show evidence of historical introgression between non-sister species, which is difficult to reconcile with their proposed role as speciation genes.

## Materials and Methods

### Study System

The strongylocentrotid family of sea urchins contains nine species in four genera, broadly distributed across the North Pacific. Two genera are monotypic: *Pseudocentrotus* (*P. depressus*) and *Hemicentrotus* (*H. pulcherrimus*). *Mesocentrotus* contains *M. nudus* (formerly *Strongylocentrotus nudus*) and *M. franciscanus* (formerly *S. franciscanus*), and *Strongylocentrotus* contains five species: *S. purpuratus*, *S. intermedius*, *S. pallidus*, *S. droebachiensis*, and *S. fragilis* (formerly *Allocentrotus fragilis*). The phylogeny is consistent with a West Pacific common ancestor and subsequent colonization of the East Pacific (Kober & Bernardi, 2013). The ranges of four of the species are limited to the West Pacific: *P. depressus*, *M. nudus*, *H. pulcherrimus*, and *S. intermedius*. The other five species have overlapping ranges in the East Pacific: *M. franciscanus*, *S. purpuratus*, *S. pallidus*, *S. droebachiensis*, and *S. fragilis*. Two of the younger *Strongylocentrotus* species, *S. pallidus* and *S. droebachiensis*, are Holarctic and co-occur in the West Pacific, the East Pacific, and the North Atlantic. Sympatric species generally have overlapping depth ranges and spawning times (Lessios, 2007), and previous phylogenomic studies have uncovered introgression between several extant species pairs (Glasenapp & Pogson, 2023, 2024).

### DNA Sequencing and Multiple Sequence Alignments

We used previously published Illumina HiSeq 2000 whole-genome sequence data from one individual of each species (Kober & Bernardi, 2013; Kober & Pogson, 2017; NCBI BioProject PRJNA391452), which Kober and Pogson (2017) aligned to the *S. purpuratus* Spur_3.1 reference genome. We did not realign the reads to the more recent Spur_5.0 assembly because it contains an assembly gap in *EBR1*. Sample origins, read filtering, and variant calling are described in Appendix S1.1.

Before building multiple sequence alignments of *bindin* and *EBR1*, we manually corrected their gene models, because both were fragmented and contained annotation errors in Spur_3.1 (Appendix S1.2). We defined exons from previously published cDNA sequences of *S. purpuratus bindin* (Gao et al., 1986) and *S. purpuratus* and *M. franciscanus EBR1* (Kamei & Glabe, 2003). We then generated multiple sequence alignments with MARSS (https://github.com/kordk/marss) and filled gaps in repetitive regions of *bindin* exons 4 and 5 by

Sanger sequencing (Appendix S1.2). Any remaining gaps or nucleotide sites with missing data in any species were removed. Heterozygous sites in the *bindin* and *EBR1* alignments were resolved by parsimony. If one of the two bases observed in a heterozygote was present in one or more closely related species, that shared base, the most parsimonious ancestral state, was retained. The *bindin* and *EBR1* sequences are therefore pseudohaploid. We also made multiple sequence alignments for 102 additional *S. purpuratus* genes involved in reproduction (Song et al., 2006) or showing expression in sperm or egg cells (Tu et al., 2012, 2014), using MARSS and the Spur_3.1 gene models. Three genes were split across several non-overlapping Spur_3.1 gene models, so we joined their alignments. Two genes had duplicate overlapping models, so we kept the longer alignment of each (Appendix S2.1). In these alignments, heterozygous sites were coded with IUPAC ambiguity codes rather than resolved.

### Selection Tests

We tested the multi-species multiple sequence alignments of *bindin* and *EBR1* for selection using both PAML v4.10.7 (Yang, 2007) and HyPhy v2.5.60 (Kosakovsky Pond et al., 2020). HyPhy was used to complement the PAML analyses, because it models synonymous rate variation, thus allowing *d*_S_ to vary across sites and/or branches. To test for pervasive positive selection across the whole phylogeny, we used the codeml program of PAML to compare the codon site models M7 (Beta) vs. M8 (Beta plus ω) (Yang et al., 2000) and the FUBAR program (Murrell et al., 2013) of HyPhy. To test for episodic selection, we used the HyPhy models BUSTED (Murrell et al., 2015), MEME (Murrell et al., 2012), and aBSREL (Smith et al., 2015). BUSTED tests for gene-wide episodic selection acting on at least one branch, MEME identifies individual sites under selection on a subset of branches, and aBSREL identifies individual branches with evidence of episodic diversifying selection.

For codeml, we compared M8 vs. M7 with a likelihood ratio test (2Δℓ) against a chi-square distribution with two degrees of freedom (Álvarez-Carretero et al., 2023). Because M8 can have multiple local optima, we ran codeml twenty times per alignment from random starting branch lengths (fix_blength = -1) and different starting values of ω (five runs from 0.5 and three each from 0.1, 1.1, 1.5, 2.5, 5.0), and kept the run with the highest likelihood (Bielawski & Yang, 2003; W. S. W. Wong et al., 2004). Negative 2Δℓ values were set to zero. Codon sites were considered positively selected at a Bayes empirical Bayes posterior probability ≥ 0.95 (Yang et al., 2005) in genes with a significant PAML test, and in HyPhy at a posterior probability ≥ 0.9 (FUBAR) or p < 0.05 (BUSTED, MEME, and aBSREL). To test whether these positively selected codons were concentrated in particular EBR1 domains, we compared observed and length-expected counts for each domain type (Appendix S1.3).

Because specifying the wrong topology can produce false inferences of selection, we repeated the HyPhy tests on partitions defined by the GARD program in HyPhy (Kosakovsky Pond et al., 2006). For PAML, which analyzes each alignment under a single topology, we instead reran codeml on each exon, using exon topologies inferred with IQ-TREE2 (Minh et al., 2020; Nguyen et al., 2015). For comparison with these single-exon PAML tests, we also ran BUSTED on each exon with the same topologies.

To put our *bindin* and *EBR1* selection results in context, we tested 102 additional reproductive genes (57 sperm and 45 egg genes) for selection using codeml and BUSTED, correcting for multiple tests with the Benjamini-Hochberg procedure (5% FDR). We then asked whether reproductive genes, and sperm and egg genes separately, evolve under positive selection more often than the genomic background. For the genomic background, we used the single-copy orthologs that Kober and Pogson (2017) tested for positive selection. Of their 6,520 gene models, 72 are in our reproductive set: *bindin*, *EBR1*, and 70 models of 65 additional reproductive genes. We removed these 72 models, which left 6,448 background genes. The other 37 reproductive genes were not present in their single-copy ortholog set because of the conservative paralog and length criteria they applied, so we screened them to identify which filters each gene failed and whether paralogous reads had inflated their divergence (Appendix S2.1). Because Kober and Pogson (2017) used empirical q-values rather than the Benjamini-Hochberg procedure, we classified genes in both sets as positively selected with the M8 vs. M7 likelihood ratio score that corresponded to their q-value of 0.05 (2Δℓ ≥ 6.26). We compared the proportion of positively selected genes in the background with that in all 102 reproductive genes, and in the sperm and egg genes separately, using Fisher’s exact test. Because gene length, synonymous divergence, and base composition affect the power to detect selection, we also compared the reproductive genes with background sets matched for these properties, described in Appendix S2.1.

### Introgression Tests

The *bindin* and *EBR1* gene tree topologies were discordant with the species tree and showed recombination and topology variation across each gene. To test whether the gene tree discordance was caused by introgression, we used PhyloNet-HMM (Liu et al., 2014) on multiple sequence alignments of the five *Strongylocentrotus* species and *H. pulcherrimus*, with *M. franciscanus* as the outgroup. PhyloNet-HMM tests one reticulation at a time. For *bindin*, we specified a reticulation between *S. pallidus* and *S. droebachiensis*, which show historical genome-wide introgression (Glasenapp & Pogson, 2023, 2024) and grouped together in the *bindin* gene tree. For *EBR1*, we specified a reticulation between *H. pulcherrimus* and *S. droebachiensis*, which grouped together in the *EBR1* gene tree. We ran PhyloNet-HMM 100 times on each alignment under a GTR model, with each run retaining the best of ten hill-climbing restarts. We averaged the posterior probability of introgression at each site across runs, treated sites with a mean posterior probability above 90% as introgressed, and defined introgression tracts as runs of consecutive introgressed sites. We applied the same procedure to the additional reproductive genes, with ten runs per alignment. We also report Patterson’s *D* (Durand et al., 2011; Green et al., 2010) with the underlying ABBA and BABA counts as descriptive support for the PhyloNet-HMM results rather than as an independent test (Appendix S1.4). Finally, we estimated the timing of introgression at *bindin* and *EBR1* from the ratio of *d*_XY_ within the introgressed region to *d*_XY_ across the whole gene (Fontaine et al., 2015), calibrated with the *H. pulcherrimus* – *Strongylocentrotus* divergence of 9.7-14.0 Mya (Kober & Bernardi, 2013) (Appendix S1.5).

The *EBR1* gene tree and most of the single-exon trees grouped *H. pulcherrimus* with *Mesocentrotus* and *Pseudocentrotus* rather than with its sister group, *Strongylocentrotus*, suggesting a possible second introgression event. Patterson’s *D* cannot be applied here, because with *H. pulcherrimus* as P3 and the M clade as P1 and P2, the remaining species (all *Strongylocentrotus*) share a more recent common ancestor with *H. pulcherrimus* than the M clade does and thus cannot serve as the outgroup. Instead, we asked whether *H. pulcherrimus* is unusually close to the M clade at *EBR1* compared with the rest of the genome, using the *D*_3_ statistic (Hahn & Hibbins, 2019), which is computed from pairwise distances within a triplet and requires no outgroup. Like Patterson’s *D*, *D*_3_ is designed for genome-wide application, and ranking individual loci can favor false positives in low-diversity regions (Martin et al., 2015).

Therefore, we use it only to describe where *EBR1* falls in the genome-wide distribution, not as a formal test of introgression. Under the species tree with equal substitution rate, *H. pulcherrimus* and *Strongylocentrotus* are equally distant from the M clade, and *D*_3_ is expected to be zero.

Introgression between *H. pulcherrimus* and the M clade would reduce their distance and make *D*_3_ negative. Because differences in substitution rate between lineages also shift *D*_3_, we ranked *EBR1* within the *D*_3_ distribution of all 6,520 single-copy orthologs and within the 652 genes whose *H. pulcherrimus* – M clade distances were comparable to that of *EBR1*. *EBR1* was identified as a candidate before this comparison, and it is among the most divergent 5% of loci for *H. pulcherrimus* – M clade divergence, well outside the low-diversity regions where outlier loci tend to be false positives (Appendix S3.1).

## Results

### *Bindin* and *EBR1* Show Strong Positive Selection

The protein-coding multiple sequence alignments were 1,260 bp for *bindin* and 7,575 bp for *EBR1*, representing 87% and 68% of the annotated *S. purpuratus* proteins, respectively. The missing sequences occur mainly in tandem repeats that vary in copy number among species and cannot be aligned across the family. These include the 7-amino-acid repeat near the end of *bindin* exon 5 and the eleven hyalin-like (HYR) repeats of *S. purpuratus* EBR1, which account for about 880 of the 1,187 missing EBR1 amino acids. We refer to individual nucleotide and codon sites by their alignment coordinates, which are mapped to the *S. purpuratus* NCBI genes (*BND*, NCBI Gene ID: 373276; *ebr1*, NCBI Gene ID: 577775) in Supplementary Table S1.

#### Bindin

*Bindin* showed strong evidence of positive selection. The PAML site model with a class of positively selected codons fit significantly better than the null model (M8 vs. M7, 2Δℓ = 42.20, p < 0.001) with 5.8% of codons falling in that class (ω=6.09; Table 1). Fourteen codon sites showed pervasive positive selection, and three of these were significant in both PAML and FUBAR (Table 1, Figure 1a). FUBAR found ten sites under pervasive negative selection.

**Figure 1.**
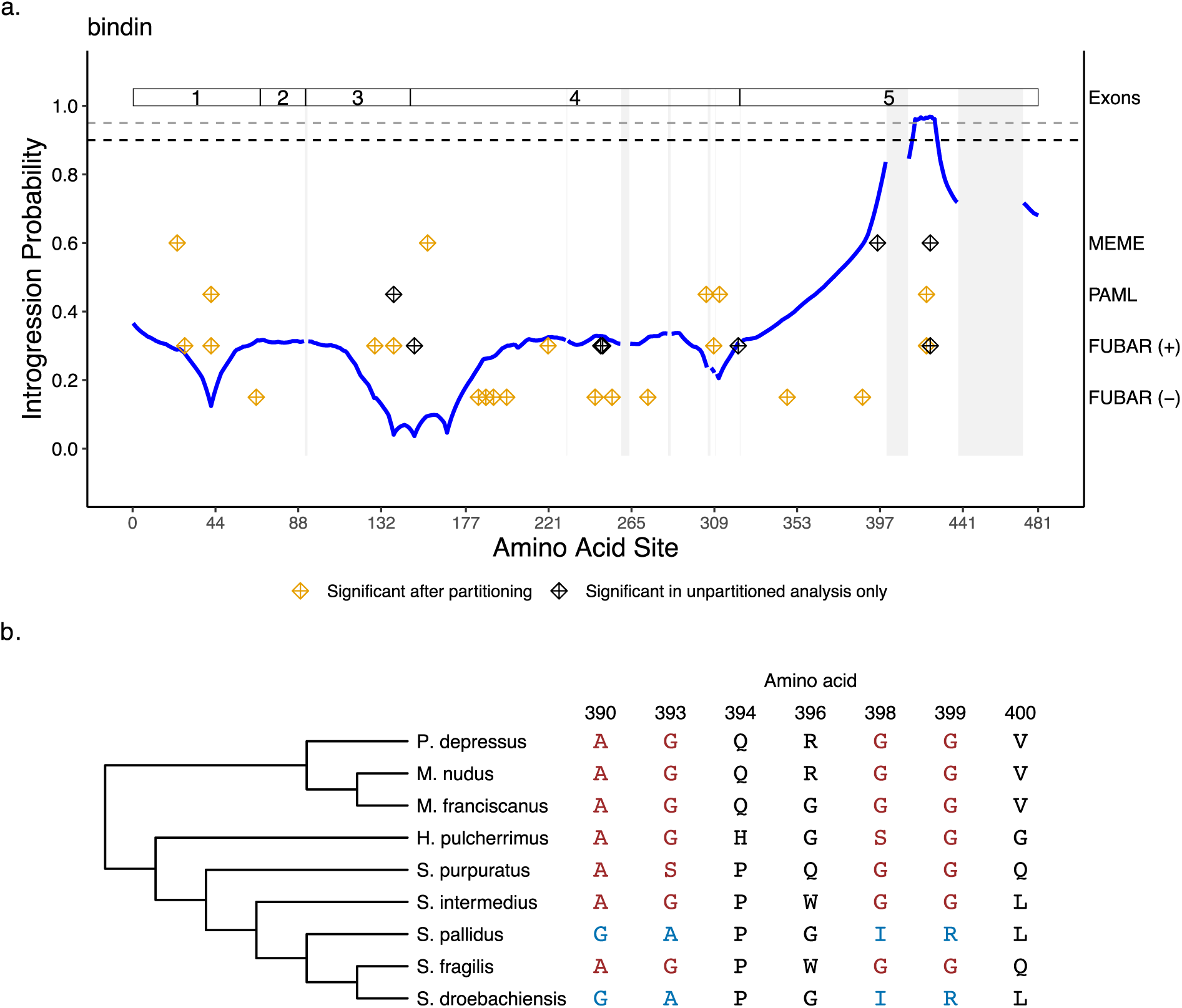
Introgression and selection at *bindin*. **a,** Posterior probability of introgression between *S. pallidus* and *S. droebachiensis* (blue line) across the *bindin* protein-coding region, in *S. purpuratus* bindin protein coordinates. Dashed lines mark 90% (black) and 95% (grey) posterior probability, and exons are labeled at the top. Positively selected codon sites identified by MEME, PAML, and FUBAR (+) and negatively selected codons identified by FUBAR (-) are marked, and codons that remained significant after accounting for recombination are shown in orange. Grey bars indicate missing data in the *bindin* alignment. **b**, Amino acid residues in the *bindin* introgression tract, shown beside the species tree, with invariant and singleton sites removed. Derived amino acids shared by *S. pallidus* and *S. droebachiensis* are blue, and the ancestral state is red. Alignment codons 389-401 correspond to amino acids 415 – 427 of *S. purpuratus* bindin (NCBI Gene ID 373276), and the full mapping is given in Supplementary Table S1.

**Table 1.**
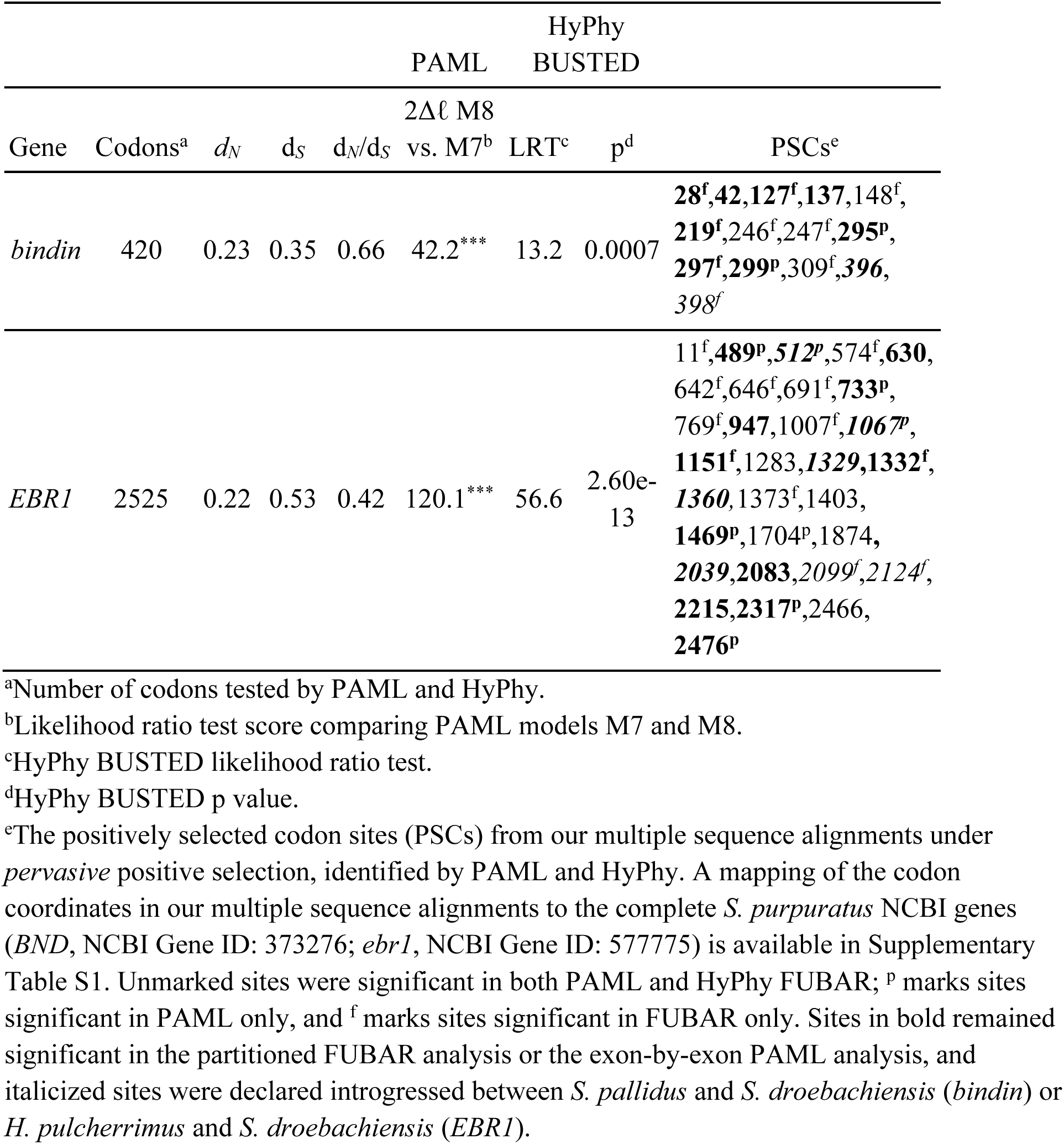
Summary of tests for positive selection at *bindin* and *EBR1*.

|  |  |  |  |  | PAML | HyPhy BUSTED |  |  |
| Gene | Codons<sup>a</sup> | *d<sub>N</sub>* | d<sub>*S*</sub> | d<sub>*N*</sub>/d<sub>*S*</sub> | 2Δℓ M8 vs. M7<sup>b</sup> | LRT<sup>c</sup> | p<sup>d</sup> | PSCs<sup>e</sup> |
|---|---|---|---|---|---|---|---|---|
| *bindin* | 420 | 0.23 | 0.35 | 0.66 | 42.2<sup>***</sup> | 13.2 | 0.0007 | **28<sup>f</sup>**,**42**,**127<sup>f</sup>**,**137**,148<sup>f</sup>, **219<sup>f</sup>**,246<sup>f</sup>,247<sup>f</sup>,**295<sup>p</sup>**, **297<sup>f</sup>**,**299<sup>p</sup>**,309<sup>f</sup>,***396***, *398<sup>f</sup>* |
| *EBR1* | 2525 | 0.22 | 0.53 | 0.42 | 120.1<sup>***</sup> | 56.6 | 2.60e-13 | 11<sup>f</sup>,**489<sup>p</sup>**,***512<sup>p</sup>***,574<sup>f</sup>,**630**, 642<sup>f</sup>,646<sup>f</sup>,691<sup>f</sup>,**733<sup>p</sup>**, 769<sup>f</sup>,**947**,1007<sup>f</sup>,***1067<sup>p</sup>***, **1151<sup>f</sup>**,1283,***1329*,1332<sup>f</sup>**, ***1360**,*1373<sup>f</sup>,1403, **1469<sup>p</sup>**,1704<sup>p</sup>,1874**,** ***2039***,**2083**,*2099<sup>f</sup>*,*2124<sup>f</sup>*, **2215**,**2317<sup>p</sup>**,2466, **2476<sup>p</sup>** |

<sup>a</sup>Number of codons tested by PAML and HyPhy.
<sup>b</sup>Likelihood ratio test score comparing PAML models M7 and M8.
<sup>c</sup>HyPhy BUSTED likelihood ratio test.
<sup>d</sup>HyPhy BUSTED p value.
<sup>e</sup>The positively selected codon sites (PSCs) from our multiple sequence alignments under *pervasive* positive selection, identified by PAML and HyPhy. A mapping of the codon coordinates in our multiple sequence alignments to the complete *S. purpuratus* NCBI genes (*BND*, NCBI Gene ID: 373276; *ebr1*, NCBI Gene ID: 577775) is available in Supplementary Table S1. Unmarked sites were significant in both PAML and HyPhy FUBAR; <sup>p</sup> marks sites significant in PAML only, and <sup>f</sup> marks sites significant in FUBAR only. Sites in bold remained significant in the partitioned FUBAR analysis or the exon-by-exon PAML analysis, and italicized sites were declared introgressed between *S. pallidus* and *S. droebachiensis* (*bindin*) or *H. pulcherrimus* and *S. droebachiensis* (*EBR1*).

BUSTED detected significant gene-wide episodic selection (p = 0.0007), and MEME identified four codon sites under episodic diversifying selection, three of which were not detected by the pervasive selection tests. Only the *S. fragilis* terminal branch showed episodic diversifying selection (aBSREL, corrected p = 0.017). GARD identified three recombination breakpoints in *bindin*, but the HyPhy selection results were largely unchanged when the tests were rerun on the partitioned data. BUSTED remained significant (p = 0.0082), as did all ten FUBAR negatively selected sites and seven of the twelve FUBAR positively selected sites. The remaining five positively selected sites had posterior probabilities of 0.85–0.89, just below the 0.90 threshold.

#### EBR1

*EBR1* also showed strong positive selection. The PAML site model with a class of positively selected codons fit significantly better than the null model (M8 vs. M7, 2Δℓ = 120.05, p < 0.001) with 3.7% of codons falling in that class (ω=4.36; Table 1). Thirty-one codon sites showed pervasive positive selection, eleven of which were significant in both PAML and FUBAR (Table 1, Figure 2a). FUBAR found 264 sites under pervasive negative selection.

**Figure 2.**
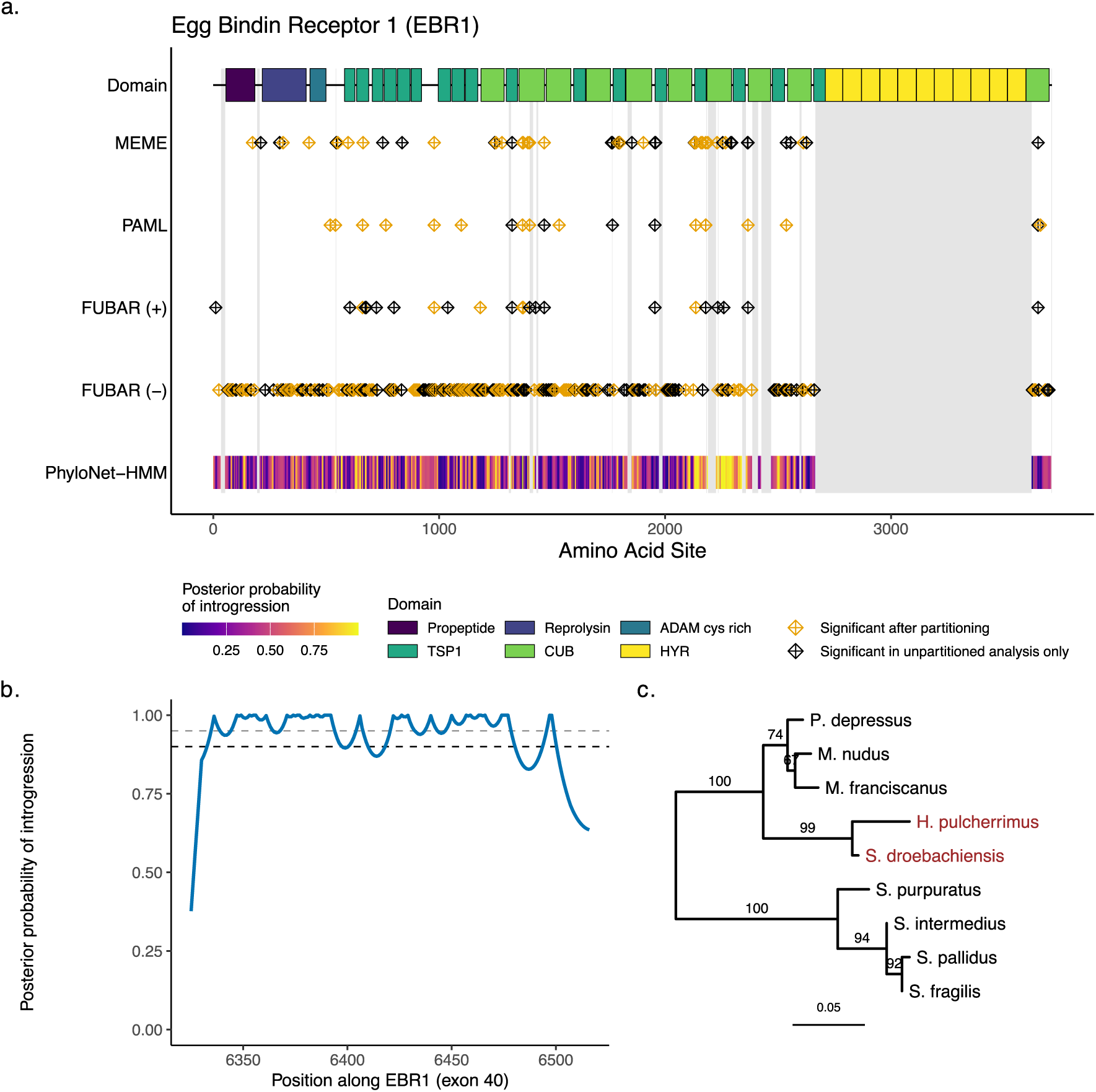
Selection and introgression at *EBR1*. **a**, Positively selected codons (MEME, PAML, and FUBAR, +) and negatively selected codons (FUBAR, -) across the *EBR1* protein-coding alignment, in *S. purpuratus* EBR1 protein coordinates, with the known EBR1 domains labeled at the top. Codon sites that remained significant in the partitioned analysis accounting for recombination are colored in orange. The posterior probability of introgression between *H. pulcherrimus* and *S. droebachiensis* (PhyloNet-HMM) is shown at the bottom, and grey bars indicate missing data in the alignment. **b**, Posterior probability of introgression across exon 40 of the *EBR1* alignment, with dashed lines at 90% (black) and 95% (grey). **c**, Maximum-likelihood gene tree for *EBR1* exon 40 (192 base pairs), rooted at the midpoint, in which *H. pulcherrimus* and *S. droebachiensis* (red) are sister taxa with 99% bootstrap support, discordant with the species tree. Branch support is from ultrafast bootstrap with 1,000 replicates (Hoang et al., 2018), and the scale bar shows substitutions per site. Exon 40 spans bases 6,325 -6,516 of the alignment and bases 6,733 – 6,924 of the complete *S. purpuratus EBR1* (NCBI Gene ID 577775), and the full mapping is given in Supplementary Table S1.

BUSTED detected significant gene-wide episodic selection (p < 0.0001), MEME identified 49 sites under episodic diversifying selection, and aBSREL detected episodic diversifying selection on nine branches, including the *P. depressus*, *S. purpuratus*, *S. intermedius*, and *S. pallidus* terminal branches. GARD inferred 29 recombination breakpoints in *EBR1*, but the gene-wide signal of selection persisted when the HyPhy selection tests were rerun on the partitioned data. BUSTED remained significant (p < 0.0001), as did six of the 23 FUBAR codons under pervasive positive selection (13 of the other 17 had posterior probabilities of 0.81-0.88). Fourteen of the 19 PAML positively selected sites remained significant (BEB ≥ 0.95) when codeml was rerun on each exon. Positively selected codons were not enriched in any EBR1 domain type, including the EBR repeats proposed to interact with bindin, and their distribution was consistent with domain length (Figure 2a; Appendix S1.3).

### Reproductive Genes Are Enriched for Positive Selection

We also tested 102 additional sea urchin reproductive genes (57 sperm genes and 45 egg genes) for positive selection with PAML and BUSTED. After FDR correction, 38 genes (37.3%) had significant BUSTED or PAML tests, 12 of which were significant in both (Supplementary Table S2). PAML identified 29 genes (28.4%) under pervasive positive selection (11/57 sperm genes; 18/45 egg genes) and BUSTED identified 21 genes (20.6%) under episodic diversifying selection (6/57 sperm genes; 15/45 egg genes). At the PAML threshold used by Kober and Pogson (2017; 2Δℓ ≥ 6.26), 31 of the 102 reproductive genes (30.4%) were positively selected, compared with 15.4% of background genes (Fisher’s exact test, p = 1.5e-4). Egg genes were enriched relative to the background (42.2%, p = 1.6e-5), but sperm genes were not (21.1%, p = 0.27). The enrichment held against background sets matched for length, synonymous divergence, and base composition (p = 0.007). It was also significant after we removed two groups of genes that may have roles outside reproduction: the meiosis and DNA repair genes, and the *suREJ* genes other than *suREJ1* (p = 3.0e-4; Appendix S2.2).

Kober and Pogson (2017) found no enrichment of positive selection among sperm and egg genes. However, 37 of our 102 reproductive genes were not in their single-copy ortholog set. Of these, 32 were excluded by the paralog filter of Kober and Pogson (2017) because an individual carried a trimorphic site (three bases at one position). These sites were rare, with a median of two per gene (0.06% of aligned sites), and in 17 of the 32 genes they occurred in a single species. The codons containing these sites were removed before our PAML analyses and therefore did not contribute to the selection signal. Among the 65 reproductive genes in their set, positive selection was no more frequent than in the background (12 of 65, 18.5%, p = 0.49), consistent with their result. The enrichment instead came from the 37 excluded genes (19 of 37, 51.4%, p = 4.1e-7), and 11 of these 19 positively selected genes belong to the hyalin-repeat, *EBR1*, or *suREJ* gene families (Appendix S2.2).

### *Bindin* and *EBR1* Show Evidence of Introgression

#### Bindin introgression between S. pallidus and S. droebachiensis

The *bindin* gene tree places *S. droebachiensis* as sister to *S. pallidus* rather than its sister taxon, *S. fragilis* (Figure 3a, b). Across the protein-coding alignment, with *M. franciscanus* as the outgroup, S*. pallidus* shares six derived nucleotide sites and five derived amino acid sites with *S. droebachiensis* (ABBA sites), but only one of each with *S. fragilis* (BABA sites; Supplementary Tables S3-S4). PhyloNet-HMM identified one 40-bp introgression tract near the end of exon 5 (Figure 1a), which contains five of the six ABBA nucleotide sites and four codons at which *S. pallidus* and *S. droebachiensis* share a derived amino acid not seen in the other species (Figure 1b). Two codon sites in the tract (396 and 398) were also under pervasive positive selection, and codon site 398 is one of the four with a shared derived amino acid (Table 1). The tract ends in the first unit of the exon 5 repeat region, most of which could not be aligned across all species and was removed from our multi-species alignment. The 40-bp tract therefore describes introgression only in the aligned sequence, and PhyloNet-HMM could not test the repeat region that follows it. In our Sanger sequences of the exon 5 repeats, the first four repeat units of *S. droebachiensis* and *S. pallidus* differ at only one nucleotide site and share a 3-bp deletion found in no other species (Figure S1). Consistent with introgression in exon 5, *S. pallidus* and *S. droebachiensis* were far less divergent in this exon (K2P 0.0030) than across the rest of *bindin* (0.0257). The ratio of their exon 5 distance to their distance across the rest of the gene (0.12) was the lowest of all 36 species pairs, compared with 0.47 for the next lowest pair (Figure 4c). Slower evolution of exon 5 is therefore unlikely to explain their reduced divergence.

**Figure 3.**
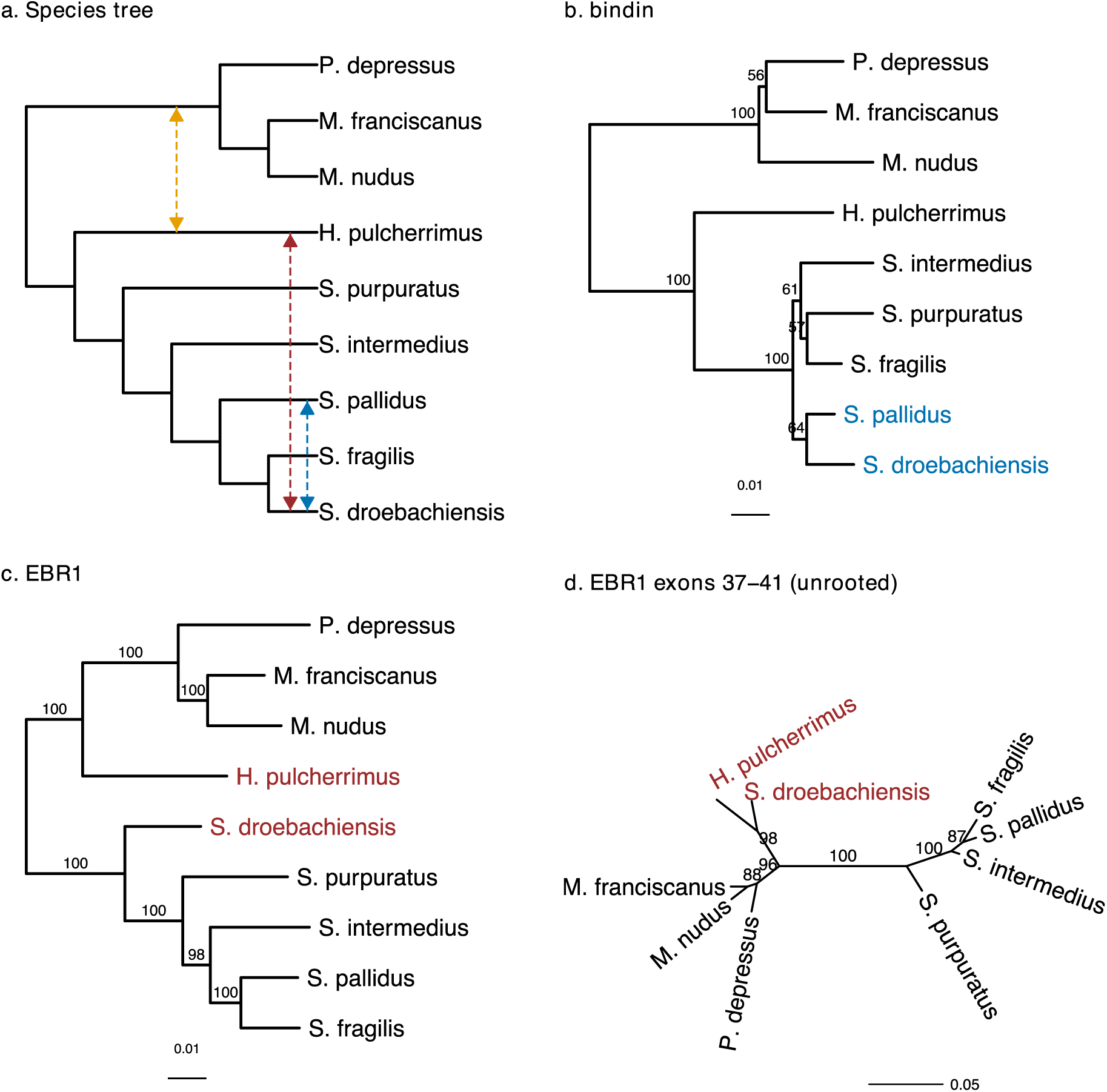
Species tree and gene trees for *bindin* and *EBR1*. **a**, Species tree for Strongylocentrotidae, shown as a cladogram, with dashed arrows depicting the putative introgression events at *bindin* (*S. pallidus* ↔ *S. droebachiensis*, blue) and *EBR1* (*H. pulcherrimus* ↔ *S. droebachiensis*, burgundy*; H. pulcherrimus* ↔ the M clade ancestor, gold). **b**, Maximum-likelihood gene tree for *bindin*, rooted at the midpoint. **c**, Maximum-likelihood gene tree for *EBR1*, rooted at the midpoint. Only the protein-coding regions of *bindin* and *EBR1* were used in tree reconstruction. **d**, Unrooted maximum-likelihood gene tree for *EBR1* exons 37-41, bases 5,923 – 6,615 of the alignment and bases 6,214 – 7,023 of *S. purpuratus EBR1* (NCBI Gene ID 577775). In **b**–**d**, the labels for the species involved in the putative introgression events are colored to match the corresponding arrow in **a**. Branch supports for **b**-**d** were obtained using ultrafast bootstrap (Hoang et al., 2018) with 1,000 replicates, and scale bars are substitutions per site.

**Figure 4.**
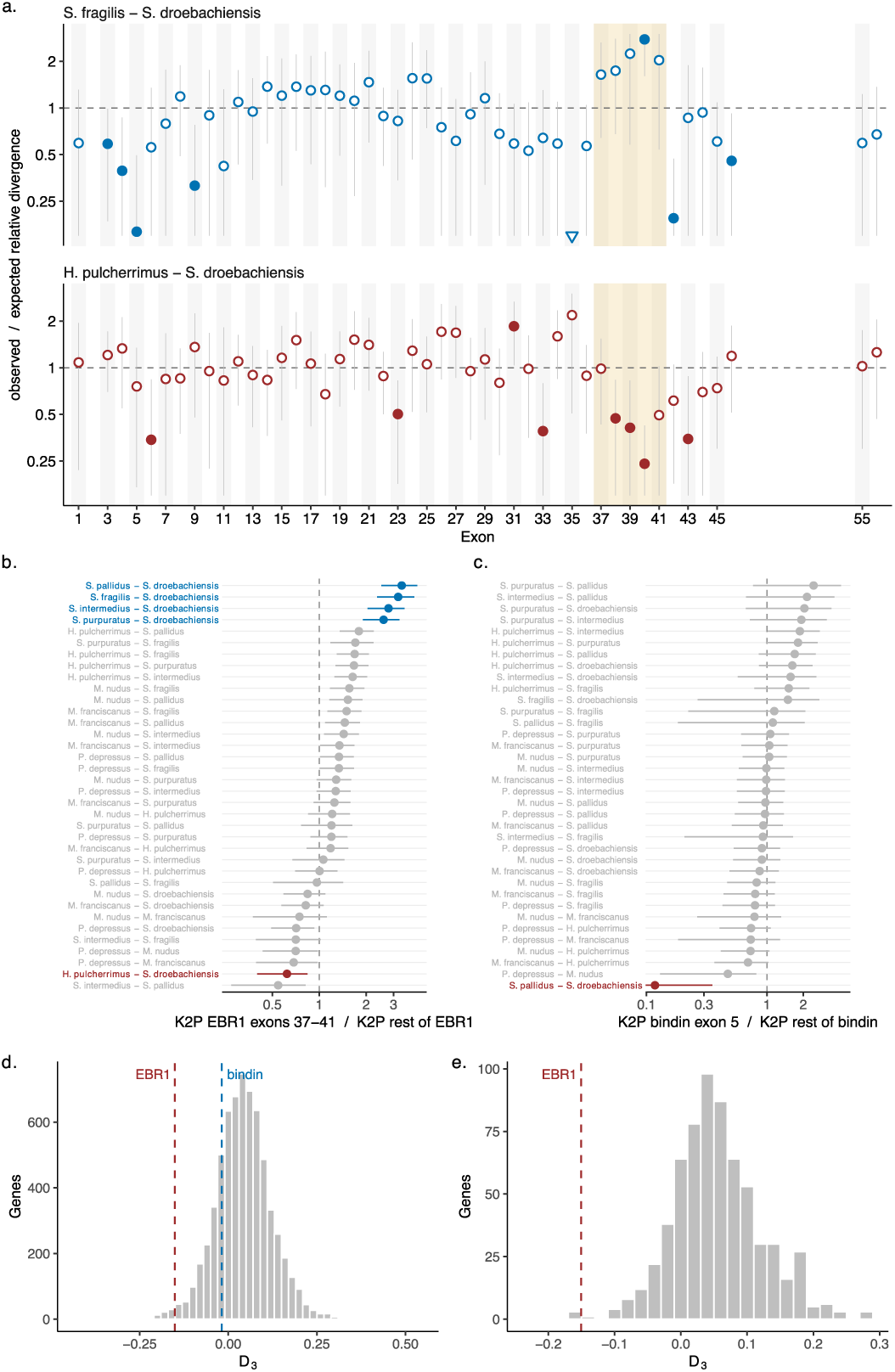
Divergence-based evidence of introgression at *EBR1* and *bindin*. **a**, Kimura 2-parameter (K2P) distance at each *EBR1* exon for two species pairs, relative to expectation. For each pair, the distance at each exon was divided by the pair’s distance across the rest of the gene, and this ratio was divided by the mean ratio of the other 35 pairs to account for rate variation among exons. A value of 1 indicates that the pair diverged at that exon at the same rate as the other pairs. Filled points are exons whose approximate 95% confidence intervals exclude 1, and the y-axis is log-scaled. The tan band marks exons 37–41, the putative region introgressed from *H. pulcherrimus* into *S. droebachiensis*, and the downward triangle marks exon 35, where *S. fragilis* and *S. droebachiensis* have a K2P distance of zero. Exons 2 and 47–54 are absent from the alignment. **b**, K2P distance at *EBR1* exons 37-41, divided by the K2P distance across the rest of *EBR1*, for all 36 species pairs. *H. pulcherrimus* and *S. droebachiensis* show the second-largest reduction, and the four pairs of *S. droebachiensis* and its congeners show the largest increases. **c**, K2P distance at *bindin* exon 5, divided by the K2P distance across the rest of *bindin*, for all 36 species pairs. *S. pallidus* and *S. droebachiensis* show the largest reduction. **d**, *D*_3_ statistic across 6,520 single-copy orthologs, with *bindin* and *EBR1* marked. **e**, *D*_3_ across the 652 orthologs whose *H. pulcherrimus* – M clade divergence is closest to that of *EBR1*. Distances in a-c use gamma-distributed rates among sites and were estimated in MEGA with standard errors from 1,000 bootstrap replicates.

#### EBR1 introgression between H. pulcherrimus and S. droebachiensis

There was also considerable phylogenetic discordance across *EBR1*. The overall tree topology for the gene places *S. droebachiensis* as the first branching member of *Strongylocentrotus*, with *H. pulcherrimus* placed as sister to the M clade (Figure 3c). This unusual placement of *S. droebachiensis* was caused by an excess of derived alleles shared by *H. pulcherrimus* and *S. droebachiensis* (Table 2), and Patterson’s *D* showed this excess in all 24 combinations of outgroup and P1 taxa (*D* = 0.04–0.49; Supplementary Tables S6–S7; Appendix S1.4). Ancestral polymorphism, whether retained through incomplete lineage sorting or maintained by balancing selection, would spread shared alleles across several species, whereas introgression would concentrate them in a single pair. The gene tree discordance was strongest in exons 37-41 (693 bp in our alignment), which contain 104 parsimony-informative sites and place *S. droebachiensis* sister to *H. pulcherrimus* with 98% bootstrap support (Figure 3d). These exons are also outliers in pairwise genetic distance, which is unusually high between the sister taxa *S. droebachiensis* and *S. fragilis* and unusually low between *H. pulcherrimus* and *S. droebachiensis* (Figure 4a, b). Because only *S. droebachiensis* leaves its species-tree position in both the gene tree and the exon 37–41 tree (Figure 3c, d), the net direction of introgression was likely from *H. pulcherrimus* into *S. droebachiensis*, although bidirectional introgression cannot be ruled out.

**Table 2.** Counts of variable sites shared between *Hemicentrotus pulcherrimus* and each *Strongylocentrotus* species across the *EBR1* coding alignment. Private sites are those at which *H. pulcherrimus* shares its base with only that species. Private derived sites are the subset at which the shared base differs from the base carried by all three M clade species.

| **taxon 1** | **taxon 2** | **Total Shared Sites** | **Private Shared Sites** | **Private Derived Sites** |
|---|---|---|---|---|
| *H. pulcherrimus* | *S. purpuratus* | 160 | 34 | 9 |
| *H. pulcherrimus* | *S. intermedius* | 119 | 13 | 0 |
| *H. pulcherrimus* | *S. pallidus* | 87 | 10 | 5 |
| *H. pulcherrimus* | *S. droebachiensis* | 225 | 81 | 20 |
| *H. pulcherrimus* | *S. fragilis* | 91 | 8 | 0 |

PhyloNet-HMM identified 653 (8.6%) nucleotide sites introgressed between *H. pulcherrimus* and *S. droebachiensis* (Figure 2a). These sites formed 83 separate tracts within the coding alignment, with a mean length of 8 bp, consistent with the high recombination detected by HyPhy GARD and the old age of the introgression. These lengths are minimum estimates, as introns and sites with missing data were not included. Seven of the 31 codon sites under pervasive positive selection in Table 1 fell completely within *H. pulcherrimus* -*S. droebachiensis* introgression tracts (codons 512, 1067, 1329, 1360, 2039, 2099, 2124), and several additional selected codons partially overlapped (codons 646, 733, 1283, 1332, 2083). Twelve of the 49 episodically selected codons (MEME) also fell completely within introgression tracts. At codon site 1220, episodic selection was significant, *H. pulcherrimus* and *S. droebachiensis* share a derived amino acid (Serine) not seen in the other species, and all three bases had posterior probabilities of introgression > 99%. Nineteen of the 264 codon sites showing pervasive negative selection also fell within introgression tracts.

The PhyloNet-HMM introgression signal was strongest in *EBR1* exons 37-41 (alignment codons 1975-2205; Figure 2a), the same region showing the strongest gene tree discordance (Figure 3d). In single-exon BUSTED tests, exon 37 showed the strongest episodic selection of any *EBR1* exon (p = 9.9e-7), and only exons 37 and 38 (p = 2.7e-4) remained significant after Bonferroni correction for 47 exons. In single-exon PAML tests, exons 37 and 38 were significant before correction (p = 0.006 and 0.003), but only exons 12 and 25 remained significant after correction. The clearest introgression tract lies in exon 40, where numerous sites reached posterior probabilities of introgression above 99% (Figure 2b). In this exon, *S. droebachiensis* shares a base with *H. pulcherrimus* at 38 of the 42 parsimony-informative sites, and with its sister species *S. fragilis* at only five. Furthermore, at six sites, *H. pulcherrimus* and *S. droebachiensis* share a unique base, while the other seven strongylocentrotid urchin species share a different base. The overall tree topology for exon 40 places *S. droebachiensis* sister to *H. pulcherrimus*, with 99% bootstrap support (Figure 2c). Exon 40 itself showed no significant selection in the individual exon tests.

#### Possible second EBR1 introgression event involving the M clade

The *EBR1* gene tree placed *H. pulcherrimus* as sister to the M clade rather than to *Strongylocentrotus* (Figure 3c), and 39 of 47 single-exon trees grouped *H. pulcherrimus* with the M clade (Supplementary Table S5). This grouping could reflect introgression between *H. pulcherrimus* and the M clade, but incomplete lineage sorting or differences in evolutionary rate among lineages could produce the same pattern. Therefore, we examined whether *EBR1* departs from the genome-wide pattern of genetic distance using *D*_3_. Genome-wide, *D*_3_ was positive (mean 0.0426 across 6,520 single-copy orthologs), indicating that *Strongylocentrotus* species are on average closer to the M clade than *H. pulcherrimus* is, as expected given the long terminal branch of *H. pulcherrimus*. *EBR1* showed the opposite pattern (*D*_3_ = -0.151), falling in the most negative 1.21% of all genes (rank 79 of 6,520; Figure 4d) and ranking third most negative among the 652 genes with comparable *H. pulcherrimus* – M clade divergence (Figure 4e). This unusually close *H. pulcherrimus* – M clade affinity at *EBR1* is consistent with a second introgression event between *H. pulcherrimus* and one or more extant or ancestral M clade lineages (Appendix S3.2).

#### Introgression at other reproductive genes

We tested the additional 102 reproductive genes for introgression between both *S. pallidus* – *S. droebachiensis* and *H. pulcherrimus* – *S. droebachiensis* using PhyloNet-HMM (Supplementary Table S2). Many of these proteins experienced small levels of introgression. *EBR1* had the eighth-highest proportion of introgressed sites between *H. pulcherrimus* and *S. droebachiensis* in this screen (10 runs; 8.9%), indicating that introgression between these two species is not unique to *EBR1*. The seven genes with a higher proportion of introgressed sites than *EBR1* were all partially introgressed (9.1%–37%), except *spermatogenesis-associated protein 6* (SPU_025715, *Sp-Spata6L*, LOC757232), in which all 395 aligned bases were declared introgressed. For introgression between *S. pallidus* and *S. droebachiensis*, 24 of the 102 additional proteins had a higher proportion of introgressed sites than *bindin* in the same screen (2.9%). This is consistent with the short *bindin* tract (40 bp) and with the genome-wide introgression previously reported between these two species, which affects an estimated 1–5% of the genome (Glasenapp & Pogson, 2023, 2024).

#### Relative timing of bindin and EBR1 introgression

Divergence within the introgressed regions suggests that introgression at *EBR1* occurred far earlier than at *bindin*. At *EBR1*, the Jukes-Cantor-corrected *d*_XY_ between *S. droebachiensis* and *H. pulcherrimus* was 0.084 across the complete alignment and 0.055 within exons 37-41.

Taking the divergence of *H. pulcherrimus* from *Strongylocentrotus* at 9.7 – 14.0 Mya (Kober & Bernardi, 2013), and assuming divergence accumulated at a constant rate, the introgression occurred roughly 6-9 Mya. Using only fourfold degenerate sites would reduce the influence of selection on this estimate, but exons 37–41 contain too few of them for a separate estimate (seven differences at 96 sites). These few sites nevertheless point to a more recent exchange, so 6–9 Mya is likely an upper bound. At *bindin*, divergence between *S. pallidus* and *S. droebachiensis* is too low for a precise estimate. The two species differ at 24 of the 1,260 aligned sites across *bindin*, but at only one of the 333 sites in exon 5, which carried the introgression signal, suggesting that the exchange at *bindin* was much more recent than at *EBR1*, likely within the last million years.

## Discussion

In the first family-wide characterization of molecular evolution across *bindin* and *EBR1* in Strongylocentrotidae, we found strong signatures of historical positive selection at both genes, consistent with previous findings of rapid adaptive evolution at gamete recognition proteins. Both genes also showed evidence of adaptive introgression between well-diverged, non-sister species. This is difficult to reconcile with *bindin* and *EBR1* playing a central role in establishing reproductive isolation early in speciation. Introgression should be suppressed near barrier loci (Elmer, 2019; Nosil, 2012; Nosil et al., 2009; Ravinet et al., 2017), and exchange between non-sister species shows that these genes remained compatible between deeply diverged lineages. These results suggest that rapid GRP diversification alone is insufficient to drive reproductive isolation in strongylocentrotid urchins, highlighting the importance of additional isolating barriers during speciation.

The three hypotheses proposed for the rapid evolution of GRPs (sperm competition, sexual conflict, reinforcement) are not mutually exclusive and make overlapping predictions. However, they differ in whether selection should be stronger on sperm or egg proteins and in which species it should be strongest (Pujolar & Pogson, 2011). Sperm competition acts on males and predicts selection on *bindin*, with at most a weaker signal on *EBR1*. Sexual conflict predicts correlated diversification of sperm and egg proteins: at high population densities, polyspermy risk favors egg protein alleles that reduce compatibility with common sperm genotypes, driving compensatory changes in sperm proteins that restore compatibility (Levitan et al., 2019; Tomaiuolo & Levitan, 2010). Reinforcement predicts stronger selection on the egg protein to avoid heterospecific fertilization, with sperm proteins evolving in response (Levitan & Hao, 2025), and faster GRP divergence between sympatric than allopatric species (Geyer & Palumbi, 2003).

Two lines of evidence argue against sperm competition as the predominant form of diversifying selection at *bindin* and *EBR1*. First, sperm competition predicts at most a weak signal of selection at *EBR1*, yet *EBR1* showed selection as strong as that of *bindin*, and positive selection was enriched in egg genes but not sperm genes relative to the genomic background.

Second, Pujolar and Pogson (2011) observed positive selection at *bindin* in all four strongylocentrotid species tested, including *S. droebachiensis*, which spawns at low densities where sperm rarely compete. Sperm competition should therefore be weak in this species, but polyspermy risk is not, as *S. droebachiensis* eggs are the most susceptible to polyspermy of the three congeners tested and some eggs face polyspermy risk even at moderate sperm availability (Levitan et al., 2007). Both observations fit sexual conflict better than sperm competition.

We cannot rule out reinforcement as the primary driver of the selection we detected, as the sympatry-allopatry comparison it requires is not possible here. Nevertheless, reinforcement is difficult to reconcile with the adaptive introgression observed at both *bindin* and *EBR1*. The current ranges of the strongylocentrotid urchins are poorly characterized and reveal little about past distributions, and the introgression we detected between currently allopatric species shows that ranges have shifted. However, Levitan and Hao (2025) found evidence of contemporary reinforcement in *M. franciscanus*, in which an *EBR1* allele that is resistant to fertilization by *S. droebachiensis* sperm is more frequent where the two species co-occur. They suggest that sexual conflict, or sexual selection more generally, may generate variation that reinforcement can then act on where species ranges overlap. Sexual conflict may therefore best account for the historical diversification we detected across the family, while reinforcement may shift allele frequencies in contact zones. Distinguishing the two will require both polymorphism and divergence data across the full *bindin* and *EBR1* genes, which previous studies have had for only short regions of each gene (Pujolar & Pogson, 2011).

Rapid evolution of reproductive proteins is a widespread phenomenon (Swanson & Vacquier, 2002; Turner & Hoekstra, 2008), but much of the evidence comes from individual genes in a few taxa (Lessios & Zigler, 2012). Our comparison of 102 reproductive genes with 6,448 background genes shows that the pattern holds in sea urchins. Unlike in *Drosophila*, where male reproductive proteins evolve rapidly in both sequence and expression (Drosophila 12 Genomes Consortium, 2007; Meiklejohn et al., 2003; Swanson et al., 2001), the selection signal among the strongylocentrotid urchins came mainly from egg genes. Egg genes were significantly enriched for positive selection relative to the genomic background, whereas sperm genes as a class were not, although *bindin* itself showed strong selection. It is unclear whether the more pervasive signals of diversifying selection on egg genes in sea urchins are a consequence of their being broadcast spawners.

Stronger selection on egg genes is expected under both sexual conflict and reinforcement, but the identity of the selected egg genes helps distinguish the two. Selection was spread across the egg set, spanning hyalin genes, *Udx* genes, *vitellogenin*, and the *EBR1* paralogs, and it extended to genes with no role in gamete recognition. For example, *Udx1*, which encodes a dual oxidase that generates the hydrogen peroxide required to complete the physical block to polyspermy (J. L. Wong et al., 2004), was one of only twelve genes significant in both the PAML and BUSTED tests. Reinforcement should favor divergence in proteins that distinguish conspecific from heterospecific sperm, not in proteins such as Udx1 that act after sperm fusion, whereas selection to avoid polyspermy can act on both. Among sperm genes, selection was concentrated in the sea urchin receptor for egg jelly (suREJ) proteins, where four of the five *suREJ* genes tested exhibited positive selection, compared with 13.5% of the remaining sperm genes. Positive selection has previously been detected in *suREJ1*, *suREJ2*, and *suREJ3* (Mah et al., 2005; Pujolar & Pogson, 2011). suREJ1 binds egg jelly to induce the acrosome reaction (Mah et al., 2005), but the expression of the other *suREJ* genes is not restricted to sperm (Gunaratne et al., 2007), so their selection may reflect roles outside reproduction. Excluding the *suREJ* genes together with the meiosis and DNA-repair genes (which may be under selection for reasons unrelated to gamete interactions) strengthened, rather than weakened, the egg bias for positive selection.

The enrichment of positive selection among reproductive genes came from genes that conservative paralog filters had removed from the previous genome-wide scan. Among the reproductive genes that passed the Kober and Pogson (2017) filters, positive selection was no more common than in the genomic background, as they reported. Most of the excluded reproductive genes carried only one or two trimorphic sites, which are expected from misalignment in highly repetitive gene families such as the hyalin-repeat, *EBR1*, and *suREJ* genes. Indeed, two of the original *EBR1* gene models (SPU_018112 and SPU_008369) contained trimorphic calls and were not tested by Kober and Pogson (2017). The criteria used to exclude these genes (often a single trimorphic site) therefore obscured strong signals of positive selection among many sea urchin reproductive genes.

Our analyses also revealed adaptive introgression at both *bindin* and *EBR1*. At *EBR1*, a clear footprint of introgression between *S. droebachiensis* and *H. pulcherrimus* was detected, and a *D*_3_ signal consistent with a second introgression event between *H. pulcherrimus* and one or more members of the M clade. The introgressed regions carried amino acid substitutions, so the exchanged alleles differed at the protein level, and some codons under positive selection fell within these regions. This runs counter to the genome-wide pattern of introgression between *S. pallidus* and *S. droebachiensis*, where introgressed ancestry is concentrated in slowly evolving, low-divergence regions depleted of positively selected genes, although a small number of positively selected genes also showed substantial introgression (Glasenapp & Pogson, 2024).

Given the large effective population sizes and high efficacy of selection expected in sea urchins (Kober & Pogson, 2013, 2017), introgressed alleles at genes under strong selection are unlikely to have persisted by drift and were more likely retained because they were favored by selection.

Introgression at *bindin* between *S. pallidus* and *S. droebachiensis* is notable because *bindin* has been proposed as a speciation gene (Blackman, 2016; Nei & Nozawa, 2011; Noor & Feder, 2006). Introgression between *S. pallidus* and *S. droebachiensis* was not itself a new finding, as the two species co-occur across their ranges in the North Pacific and North Atlantic and have well-documented prior evidence of introgression (Addison & Hart, 2005; Addison & Pogson, 2009; Glasenapp & Pogson, 2023, 2024; Harper et al., 2007; Pujolar & Pogson, 2011). Introgression between *H. pulcherrimus* and *S. droebachiensis* at *EBR1* was unexpected, given that the two diverged 9.7-14.0 Mya (Kober & Bernardi, 2013) and are currently considered allopatric. However, their ranges could have overlapped in the past and may overlap marginally in the West Pacific, where *S. droebachiensis* extends south into the Sea of Okhotsk (Vasileva et al., 2017) and *H. pulcherrimus* extends north to Rebun Island, Hokkaido (Agatsuma et al., 2006). Our divergence-based dating places the exchange at no more than 6–9 Mya, earlier than the introgression at *bindin*, and the introgressed *H. pulcherrimus* alleles are now fixed in *S. droebachiensis* in both the Pacific and the Atlantic, based on whole-genome sequencing of 29 individuals from each ocean (Glasenapp, Kober, and Pogson, unpublished data). Both results are consistent with ancient introgression.

Fixation of the introgressed *H. pulcherrimus EBR1* alleles into S*. droebachiensis* may have important consequences for its eggs, which are highly susceptible to heterospecific sperm (Levitan, 2002b; Strathmann, 1981). This susceptibility has been attributed to selection for easily fertilized eggs under sperm limitation (Levitan, 2002a, 2002b; Levitan et al., 2007), but the introgression of *EBR1* may also explain some of this feature. Furthermore, because both events involved *S. droebachiensis* and the *EBR1* introgression occurred first, introgressed *EBR1* alleles that modulated egg compatibility could have favored compensatory substitutions in *S. droebachiensis bindin*, predicting elevated adaptive diversification on the *S. droebachiensis* branch. Our branch tests did not detect this, but Pujolar and Pogson (2011) found strong diversifying selection at *bindin* in *S. droebachiensis*, so a link between the two events remains possible but speculative.

The *EBR1* introgression signal was concentrated in exons 37-41 of our multiple sequence alignment, which span the sixth core EBR repeat and parts of the fifth and seventh, a region that has been proposed to interact with bindin (Kamei & Glabe, 2003). This region also showed both pervasive and episodic positive selection, with the signal persisting in partitioned analyses, arguing against gene-tree misspecification as the cause. Introgressed alleles in this region would be expected to face negative selection because an egg receptor from another species should bind sperm adapted to *S. droebachiensis* eggs less efficiently. However, under sexual conflict, reduced compatibility with conspecific sperm could itself have been favored if it lowered the risk of polyspermy. *EBR1* is also expressed only in females, so introgressed alleles would also have been invisible to selection in males. High recombination, evident within *EBR1* and in the rapid decay of linkage disequilibrium in sea urchins (Brennan et al., 2019), may have decoupled advantageous *EBR1* variants from deleterious ones before selection acted on them in females. Together, these factors could have allowed introgressed *EBR1* alleles to escape negative selection and spread in *S. droebachiensis*.

Although sea urchin GRPs sometimes experience rapid diversification, it is unlikely that their divergence commonly causes reproductive isolation. *Bindin* evolves only moderately fast compared with other sea urchin proteins and with reproductive proteins of other invertebrates (Geyer et al., 2020; Lessios & Zigler, 2012), appears to be under positive selection in fewer than half the genera studied thus far, and sometimes evolves under purifying selection (Geyer et al., 2020). Even where rapid *bindin* divergence does occur, there appears to be a threshold level of divergence necessary for it to act as a true barrier locus, as species whose *bindins* differ at fewer than 1% of nonsynonymous sites (4-6 amino acids) remain fully compatible (Zigler et al., 2005). Gametic incompatibilities are also rarely bidirectional (McCartney & Lessios, 2004; Strathmann, 1981; Zigler et al., 2005), and asymmetric incompatibilities alone cannot prevent interspecific gene flow (Addison & Pogson, 2009). In *Arbacia* (Metz et al., 1998), *Heliocidaris* (Binks et al., 2012), and *Pseudoboletia* (Zigler et al., 2012) species have diverged and remained distinct with little *bindin* divergence. The clearest case in which GRPs may have contributed to the evolution of reproductive isolation appears to be the Indo-Pacific *Echinometra* species, where strong reciprocal incompatibilities have formed between recently diverged sympatric species (Metz et al., 1994; Palumbi & Metz, 1991; Zigler et al., 2005).

Within Strongylocentrotidae, gametic incompatibilities have not been an effective barrier to introgression, and the signal of introgression does not appear to be related to *bindin* or *EBR1* divergence (Glasenapp & Pogson, 2023). The introgression we observed between non-sister taxa at both *bindin* and *EBR1* is inconsistent with their involvement in reproductive isolation because genes affecting reproductive isolation should not flow readily between species and should maintain species boundaries (Nosil & Schluter, 2011; Wu, 2001). *H. pulcherrimus* and *S. droebachiensis* diverged 9.7–14.0 Mya, but the introgression at *EBR1* occurred no more than 6–9 Mya, so the two lineages evolved independently at *EBR1* for millions of years before exchanging alleles. The exchange probably followed or overlapped the divergence of *S. droebachiensis* from its closest relatives (4.2–6.1 Mya; Kober & Bernardi, 2013), although introgression into their common ancestor cannot be ruled out. It remains unclear how long complete reproductive isolation takes to evolve in broadcast spawners, and in sea urchins it does not appear to depend on time alone. For example, complete gametic incompatibility evolved within about 1.5 million years between two *Echinometra* species, while two *Arbacia* species remain fully compatible after at least 5 million years (Zigler et al., 2005). Hybrid inviability appears to be absent between echinoid species that diverged less than 5 million years ago and is sometimes present in species pairs that diverged 5-10 million years ago (Lessios, 2007). Limited gene flow between *H. pulcherrimus* and *S. droebachiensis* at this stage of divergence is therefore not surprising, but the involvement of *EBR1* is surprising because barrier loci should resist introgression, even where gene flow continues elsewhere in the genome. More work is needed to identify other potential reproductive isolating barriers across diverse groups and to quantify their relative strengths.

The term “species-specific” is used widely in the literature to describe sea urchin fertilization and the interaction between bindin and EBR1, based on early studies of highly divergent taxa in which heterospecific mixtures of gametes gave fewer fertilizations (Summers & Hylander, 1975) and isolated bindin agglutinated only conspecific eggs (Glabe & Vacquier, 1977). The term is misleading because it implies that hybrid crosses are either impossible or extremely rare. In reality, hybrid crosses in laboratory no-choice experiments are generally successful between congeneric species pairs in at least one direction, and even inter-ordinal crosses can be made between sea urchins and sand dollars (Brookbank, 1970; Flickinger, 1957; Fujisawa, 1993; Moore, 1957). Natural hybridization has also been detected in at least five sea urchin genera, including *Diadema*, *Lytechinus*, *Strongylocentrotus*, *Pseudoboletia*, and *Arbacia* (Addison & Hart, 2005; Lessios et al., 2012; Lessios & Pearse, 1996; Zigler et al., 2012; Zigler & Lessios, 2004). In *Diadema*, bindin has introgressed between the sister species *D. paucispinum* and *D. savignyi*, and the frequency of natural hybrids indicates that bindin is not an efficient barrier to heterospecific fertilization (Lessios, 2024). Our finding of adaptive introgression at both *bindin* and *EBR1* is consistent with these observations, since introgression at these loci requires successful heterospecific fertilization. For these reasons, sea urchin fertilization should be described as species-selective rather than species-specific (Vacquier et al., 1995).

Our analyses were limited by the repetitive structure of both *bindin* and *EBR1*. Both genes contain tandem repeat regions of variable length within and between species, precluding accurate reference genome alignment, variant calling, and multiple sequence alignment. Near the end of *bindin* exon 5, there is a repeated motif of 21 nucleotides (7 amino acids) that varies widely in copy number among the *Strongylocentrotus* species, prohibiting multi-species alignments. Additionally, the *S. purpuratus* EBR1 contains eleven hyalin-like (HYR) repeats of around 81 amino acids in length that are thought to function in species selectivity during gamete binding (Kamei & Glabe, 2003). These repeats are not present in *M. franciscanus* (Kamei & Glabe, 2003) and were not included in our multi-species multiple sequence alignments. Our gene-wide inferences of positive selection thus apply to only the alignable portions of each gene. Unfortunately, we could not test whether selection drove the considerable diversification in the repeat region at the end of *bindin* exon 5 or the hyalin-like repeat region of EBR1. In our data, both sections had too few phylogenetically informative sites to trace their evolutionary origin and diversification.

Our inference of selection at *bindin* and *EBR1* also rests on a single pseudohaploid sequence per species. Resolving heterozygous sites as the ancestral base removes rather than adds apparent substitutions and is therefore conservative. With one sequence per species, however, some differences between species may be polymorphisms that are still segregating rather than fixed substitutions, and without polymorphism data we could not separate the two or apply McDonald-Kreitman tests. In addition, the codon models we used assume that each substitution changes one nucleotide, and substitutions that change two or three nucleotides in a codon at once, which are common in empirical alignments, can inflate inferences of episodic positive selection (Lucaci et al., 2023). A more complete analysis of protein structure, polymorphism, and divergence for these genes will require long-read assemblies that span the repeat regions, RNA-Seq to verify predicted *bindin* and *EBR1* gene models, and population-level sampling and resequencing.

In summary, *bindin* and *EBR1* have evolved rapidly under positive selection within the strongylocentrotid sea urchin family, and the features of this selection point to sexual conflict as the primary selective force. Both genes have also experienced historical adaptive introgression between non-sister species, which is difficult to reconcile with a role as barrier loci and supports describing sea urchin fertilization as species-selective rather than species-specific. Distinguishing the selective forces acting on these proteins will require quantifying *bindin* and *EBR1* polymorphism within species to test whether GRP divergence reflects population density or hybridization potential. A deeper understanding of strongylocentrotid speciation will require re-evaluating reproductive isolating barriers beyond *bindin* and *EBR1*.

## Data Accessibility Statement

The data and code supporting this study’s findings will be available on Dryad upon publication (DOI: 10.5061/dryad.s4mw6m9dp). Raw sequence reads are available in the NCBI SRA (BioProject PRJNA391452).

## Acknowledgments

Funding for data collection for the study was provided by the National Science Foundation (DEB-1011061), the STEPS Foundation, Friends of Long Marine Lab, and the Myers Trust. The funding bodies did not participate in research design, sample collection, data analysis, or manuscript writing. We thank Qiqige Wuyun for their help with PhyloNet-HMM and Kord Kober, Pete Raimondi, and Russ Corbett-Detig for their helpful comments on the manuscript. Computational analyses were performed on the Hummingbird computational cluster at UC Santa Cruz, and we thank Rion Parsons and Jeffrey Weekley for system administration and technical support. The authors have no conflicts of interest to declare.

## Author Contributions

M.R.G. and G.H.P. designed the research, performed the research, analyzed the data, and wrote the paper.

